# Variant effect taxonomy for CWH43 variation in normal pressure hydrocephalus

**DOI:** 10.64898/2026.12.17.774748

**Authors:** Zhihan Yan, Yue Liu, Jing Wang, Zheng Wei, Yu Cheng, Haowei Cao, Anan Li, Dejun Yang

## Abstract

CWH43 variants have been reported in normal pressure hydrocephalus, but their interpretation remains complicated by heterogeneous genetic, population, computational, structural, and functional evidence. We developed an evidence-tiered CWH43 variant-effect taxonomy that organizes reported variants into three route-specific categories: an internal D3 architecture-disruption route represented by L533Ter/residue-533 truncation, a C-terminal trafficking-perturbation route represented by K696fs/Lys696AsnfsTer23, and missense comparators represented by A626V, A469S, and I292T. ClinVar and gnomAD provided public annotation and population context, whereas AlphaMissense, ConSurf, human PrankWeb/P2Rank, DoGSiteScorer, published K696fs functional data, and prior residue-533 structural evidence provided route-specific support. The taxonomy prioritizes A626V for future testing, outlines a framework for selecting gnomAD-derived candidate and control variants, and nominates CWH43-dependent membrane-targeting vulnerability as a testable convergence model. Membrane topology, protein maturation, and trafficking-signal accessibility provide additional considerations for route-specific validation. This framework offers a transferable approach to organizing heterogeneous evidence in incompletely characterized disease-associated genes, supporting molecular interpretation and functional prioritization rather than clinical pathogenicity classification.

## Introduction

Normal pressure hydrocephalus (NPH), including idiopathic NPH, is an aging-associated and potentially treatable neurological syndrome characterized by ventriculomegaly, gait or balance impairment, cognitive decline, and urinary dysfunction^1–3^. It usually occurs after 60 years of age and remains clinically important because symptoms overlap with other age-associated neurological disorders while selected patients may improve after cerebrospinal fluid diversion^1–3^. Population-based studies estimate possible idiopathic NPH in approximately 1-3% of older adults, with higher estimates reported in advanced-age cohorts, yet the disorder remains underdiagnosed and undertreated^2,4^. NPH therefore sits at the intersection of clinical neurology, aging biology, cerebrospinal fluid biology, and genomic medicine. Increasing evidence suggests that NPH should not be viewed as a single uniform disease process, but rather as a syndrome that may arise from multiple biological routes, including cerebrospinal fluid malabsorption, vascular dysfunction, congenital or developmental susceptibility, epithelial and ciliary abnormalities, and genetic risk^2,5–7^. This heterogeneity creates a need for genomic interpretation frameworks that connect reported variants to plausible molecular consequences while preserving clear boundaries between current evidence, future validation, and clinical classification.

*CWH43* has emerged as a mechanistically informative gene in this growing NPH genetics field. Prior genetic and model-based studies identified *CWH43* deletions in idiopathic NPH and connected Cwh43 deficiency to GPI-anchor-related biology, ventricular enlargement, gait or balance abnormalities, and ciliary changes^8^. Subsequent cohort studies identified additional truncating, frameshift-associated, and missense CWH43 variants and suggested that variant carriers may show distinct clinical or radiographic features compared with non-carriers, although these relationships require validation in larger and more diverse cohorts^9,10^. A recent population-aware reassessment of reported CWH43 variants highlighted the limitations of uniformly high-penetrance interpretations and the need to distinguish population-level susceptibility from variant-specific molecular consequences^11^. Reported CWH43 variants considered here include recurrent truncating or frameshift-associated variants, such as L533Ter/residue-533 truncation, also annotated in some reports as L533Terfs, and K696fs/Lys696AsnfsTer23, together with reported missense comparators, including I292T, A469S, and A626V^8–10^. *CWH43* encodes a multi-pass membrane protein implicated in GPI-anchor remodeling and membrane-associated trafficking biology^12–15^. For such proteins, variant effects may depend not only on regional structural integrity but also on membrane topology, protein maturation, and the accessibility of trafficking determinants. For interpretation purposes, we use an operational architecture in which the C-terminal D3 module spans residues 407-699. This region contains the residue-533 truncation boundary and several reported missense comparators, whereas K696fs/Lys696AsnfsTer23 alters the extreme C-terminal sequence context. These differences suggest that reported CWH43 variants should not be collapsed into a single generic loss-of-function model.

Public databases further complicate interpretation. ClinVar and gnomAD provide essential public annotation and population-observation context, but they do not by themselves establish whether a reported CWH43 variant is disease-causing, benign in all biological contexts, or functionally neutral^16–18^. Population observation is especially important for CWH43 because several variants considered in this framework are present in gnomAD. Thus, public annotation, population frequency, cohort reporting, computational prediction, structural context, and functional evidence must be treated as distinct but complementary evidence layers.

Variant-effect taxonomy should be distinguished from clinical variant classification. Clinical classification frameworks, exemplified by ACMG/AMP guidelines, aim to assign pathogenicity categories for diagnostic and clinical decision-making^19^. By contrast, the taxonomy used here organizes variants by predicted proximal molecular route, evidence maturity, and validation need when current evidence does not yet support definitive clinical classification. This distinction is particularly important for CWH43 because reported variants may also be population-observed, public annotations are not uniformly disease-supportive, functional evidence is limited, and the endogenous role of mammalian CWH43 remains incompletely defined. In this setting, taxonomy provides an evidence-organizing framework for hypothesis generation and experimental prioritization, not a substitute for pathogenicity classification.

K696fs illustrates the need for route-specific interpretation. Prior CWH43 work reported alteration of the extreme C-terminal sequence, including loss of the putative YF export signal and gain of a KKXX/KKKS-like sequence, together with altered ER/Golgi localization and failure to rescue CD59 lipid-microdomain association^8^. Established ER retrieval-signal biology supports the potential relevance of C-terminal dilysine motifs, whose recognition depends on their cytosolic accessibility^20–22^. K696fs therefore provides a function-supported C-terminal trafficking comparator rather than a second example of the residue-533 internal D3 architecture-disruption route.

Prior structure-guided analysis of the residue-533 truncation supports its interpretation as an internal D3 architecture-disruption route rather than a distal-tail loss^23^. In the present study, this prior work is used as a prior structural anchor for the L533Ter route rather than as a repeated residue-level structural-dissection workflow. Because reported CWH43 variants differ in variant type, protein position, population context, and available functional support, the central interpretive problem is not whether CWH43 variation can be grouped under a broad loss-of-function label, but whether different reported variants enter distinct evidence-supported routes requiring different validation strategies. Here, we present an evidence-tiered CWH43 variant-effect taxonomy for genomic interpretation of *CWH43*-associated normal pressure hydrocephalus. By integrating reported variant context, ClinVar/gnomAD public annotation, AlphaMissense, ConSurf, human variant-context and architecture-level support layers, published K696fs functional evidence, and prior residue-533 structural evidence, we distinguish an internal D3 architecture-disruption route, a C-terminal trafficking-perturbation route, and reported missense comparators. The framework incorporates membrane-associated structural and functional considerations into route-specific validation priorities while outlining a framework for future selection of gnomAD-derived candidate and control variants. It thereby complements population-aware genetic interpretation with a molecular framework for hypothesis generation and functional prioritization.

## Results

### Reported CWH43 variants occupy distinct molecular contexts requiring route-specific interpretation

Reported CWH43 coding variants were first organized into an evidence-tiered framework that separates reported variant status from inferred molecular route. This framework places L533Ter/residue-533 truncation as an internal D3 truncating anchor, K696fs/Lys696AsnfsTer23 as a C-terminal frameshift/trafficking-perturbation route, and A626V, A469S, and I292T as reported missense comparators requiring additional prioritization and validation (Fig. 1a-d; Supplementary Fig. S1; Supplementary Table S2). This organization was designed to avoid collapsing truncating, frameshift-associated, and missense variants into a single generic loss-of-function group before route-specific evidence had been evaluated.

**Figure 1.**
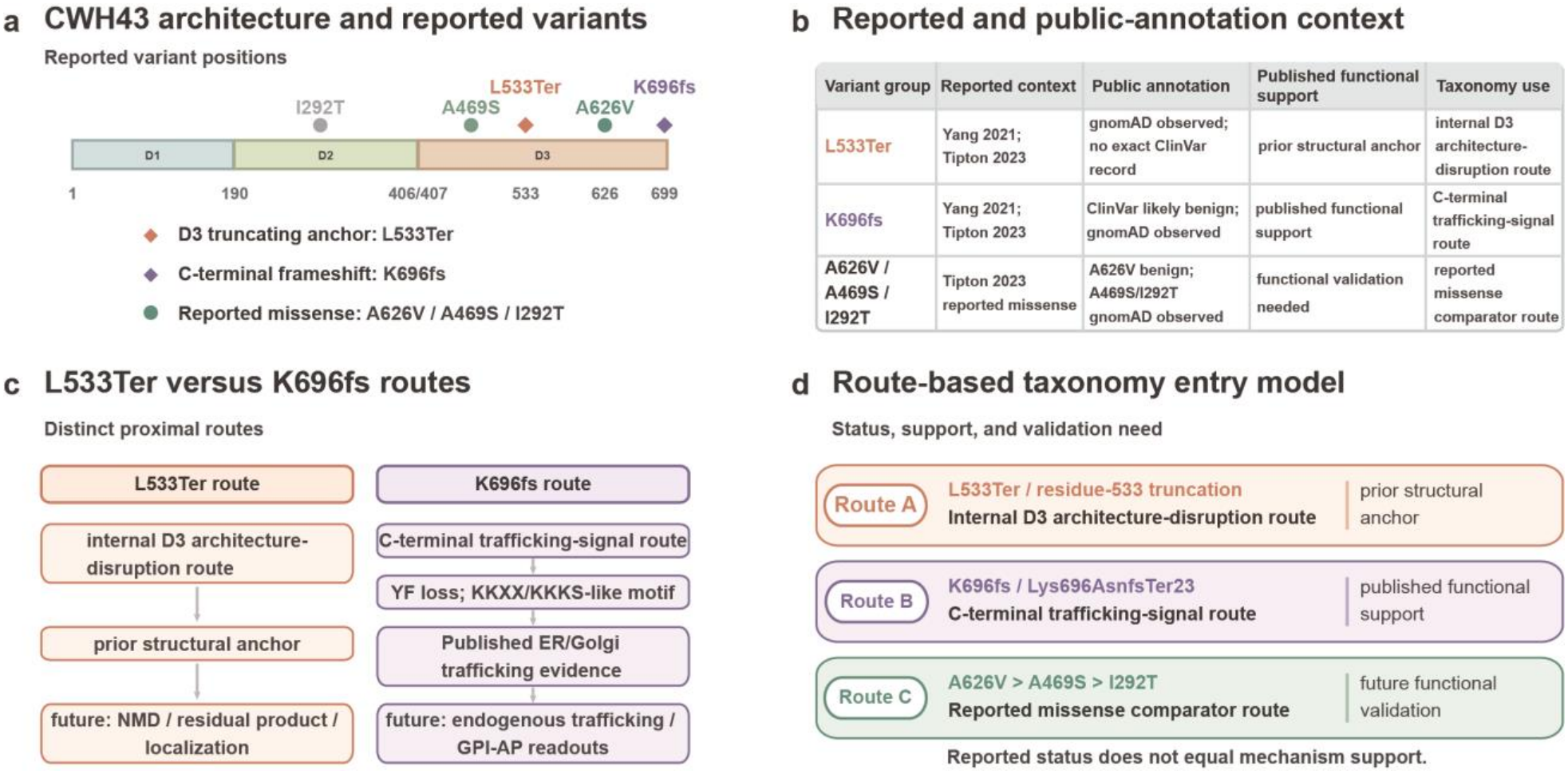
Reported CWH43 variants occupy distinct architecture-level contexts and enter separate interpretive routes. a, Linear CWH43 architecture showing the operational D1-D3 framework and reported variants considered in this study. L533Ter maps within the C-terminal D3 module, K696fs/Lys696AsnfsTer23 maps near the C terminus, A469S and A626V map within D3, and I292T maps outside D3. b, Reported and public-annotation context for the five reported variants. L533Ter is population-observed in gnomAD without an exact ClinVar record identified in the current review; K696fs has a ClinVar likely benign annotation and is population-observed in gnomAD; A626V has a ClinVar benign annotation and is population-observed; and A469S and I292T are population-observed in gnomAD without exact ClinVar records identified in the current review. ClinVar and gnomAD are used as public annotation and population-context resources, not as standalone pathogenicity classifiers. c, Route contrast between L533Ter/residue-533 truncation and K696fs/Lys696AsnfsTer23. L533Ter is interpreted as an internal D3 architecture-disruption route supported by human architecture-level analyses and prior residue-533 structural evidence used as a prior structural anchor, whereas K696fs is treated as a distinct C-terminal trafficking-perturbation route with published functional support. Prior CWH43 work reported altered ER/Golgi localization and impaired rescue of CD59 lipid-microdomain association for K696fs, supporting a distinct trafficking-perturbation route; the proposed signal mechanism depends on motif accessibility. d, Route-based taxonomy entry model separating the internal D3 architecture-disruption route, the C-terminal trafficking-perturbation route, and reported missense comparators. A626V, A469S, and I292T are retained as reported missense comparators, not established pathogenic variants. Reported status does not equal mechanism support. The trafficking-signal route depicted in the figures corresponds to the C-terminal trafficking-perturbation route in the text; altered motif function is a candidate proximal mechanism.

ClinVar and gnomAD were incorporated as public annotation and population-context resources rather than as standalone pathogenicity classifiers. L533Ter was population-observed in gnomAD without an exact ClinVar record identified in the current review; K696fs had a ClinVar likely benign annotation and was population-observed in gnomAD; A626V had a ClinVar benign annotation and was population-observed; and A469S and I292T were population-observed in gnomAD without exact ClinVar records identified in the current review (Fig. 1b; Supplementary Table S1). These observations reinforced the need to distinguish cohort reporting, public annotation, population frequency, functional support, and structural interpretation as separate evidence layers.

K696fs was separated from the residue-533 internal D3 route and assigned to a C-terminal trafficking-perturbation route based on published CWH43 functional evidence showing altered ER/Golgi localization and impaired CD59 lipid-microdomain rescue^8^. The altered C-terminal sequence provides a candidate trafficking-signal mechanism whose functional interpretation depends on motif accessibility^20–22^ (Fig. 1c; Supplementary Fig. S8; Supplementary Table S6). In contrast, A626V, A469S, and I292T were retained as reported missense comparators for future functional testing (Fig. 1d).

### Human variant-context support layers prioritize D3 and reported missense comparators for future testing

Having separated reported variants into distinct interpretive routes, we next asked whether human variant-context prediction and conservation layers provide orthogonal support for D3 regional prioritization and missense-comparator ranking. AlphaMissense was used as a predicted missense-sensitivity support layer^24^, whereas ConSurf was used as an evolutionary-conservation support layer^25,26^. These layers were mapped across the operational D1-D3 framework together with reported variant positions (Fig. 2a). Truncating and frameshift variants were shown for context, whereas AlphaMissense-based interpretation was restricted to missense substitutions. AlphaMissense and ConSurf were used to prioritize reported missense comparators within the human CWH43 context, not to infer variant-specific pathogenicity or a validated molecular mechanism.

**Figure 2.**
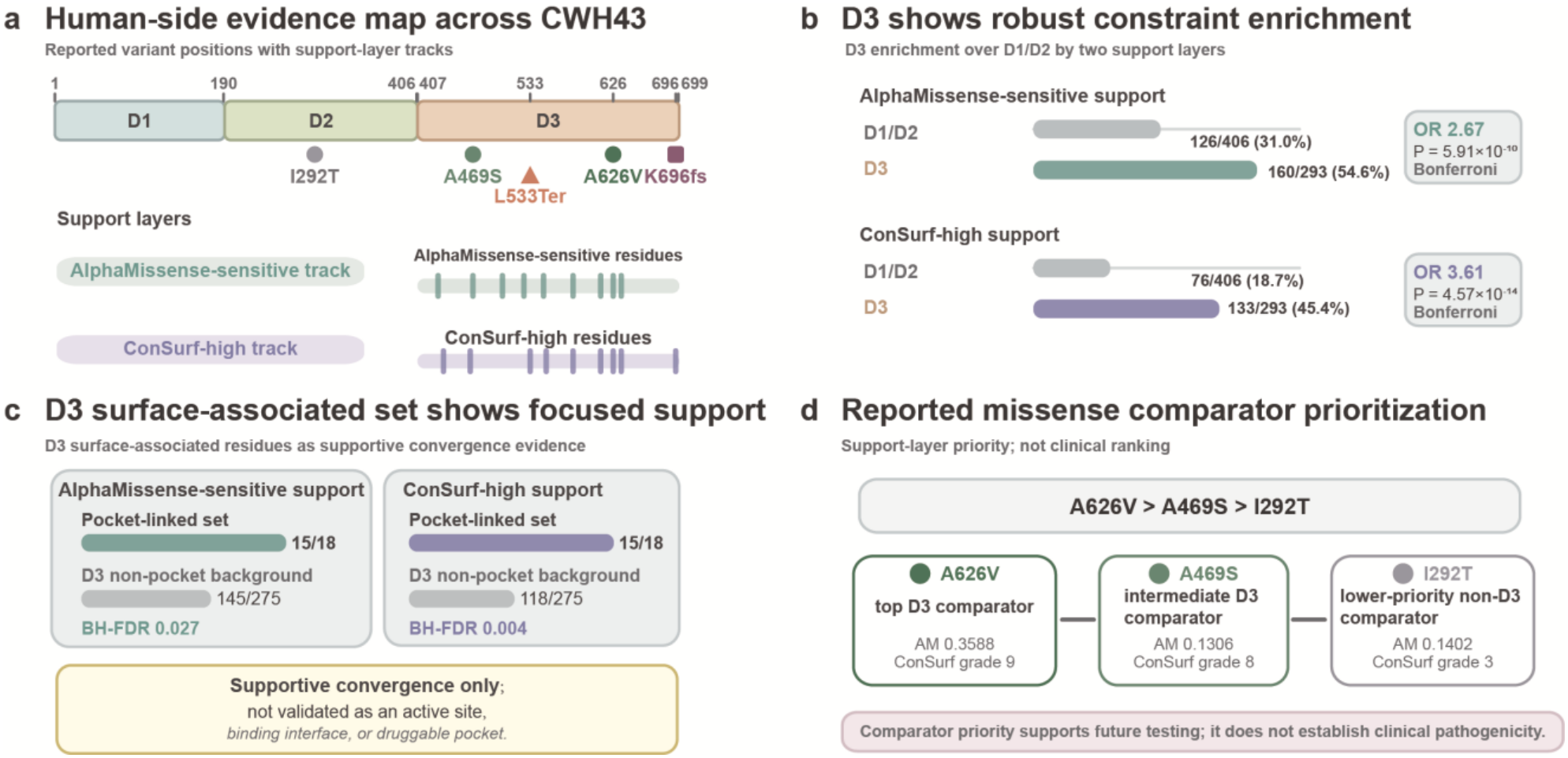
Human variant-context support layers prioritize D3 and reported missense comparators for future testing. a, Human variant-context evidence map across CWH43 showing reported variant positions together with two support layers. AlphaMissense is used as a predicted missense-sensitivity layer, whereas ConSurf is used as an evolutionary-conservation layer. Truncating and frameshift variants are shown for context; AlphaMissense-based interpretation is restricted to missense substitutions. b, D3 shows robust enrichment for AlphaMissense-sensitive and ConSurf-high residues relative to the upstream D1/D2 background. AlphaMissense-sensitive residues were enriched in D3 relative to D1/D2, and the combined human/rat ConSurf-high flag showed a parallel enrichment pattern. These enrichment results support D3 as a prioritized C-terminal module for CWH43 variant-effect interpretation. c, A D3 surface-associated residue set shows focused AlphaMissense and ConSurf support relative to a D3 non-pocket background. This residue set is treated as a supportive convergence layer only and does not constitute active-site, binding-interface, or druggable-pocket validation. d, Reported missense comparator prioritization. A626V is prioritized as the top D3 missense comparator because it combines D3 context, a relatively higher AlphaMissense substitution score, and high full-length ConSurf conservation. A469S is retained as a lower-support D3 comparator, and I292T is retained as an upstream non-D3 comparator rather than a D3-linked mechanistic candidate. This integrated prioritization is based on regional context, prediction and conservation, rather than AlphaMissense scores alone or clinical pathogenicity.

D3 showed robust enrichment for AlphaMissense-sensitive residues relative to the upstream D1/D2 background. AlphaMissense-sensitive residues were enriched in D3 compared with D1/D2 (160/293 versus 126/406; OR = 2.67; P = 5.91 x 10^-10). The combined human/rat ConSurf-high flag showed a parallel enrichment pattern, with D3 enriched relative to D1/D2 (133/293 versus 76/406; OR = 3.61; P = 4.57 x 10^-14) (Fig. 2b; Supplementary Fig. S2; Supplementary Table S4). These results support D3 as a prioritized C-terminal module for CWH43 variant-effect interpretation.

An 18-residue prior structural-anchor/Pocket 1-linked D3 surface-associated set also showed focused AlphaMissense and ConSurf support relative to a D3 non-pocket background (Fig. 2c). This enrichment was treated as supportive convergence evidence and does not constitute active-site, binding-interface, or druggable-pocket validation. Human PrankWeb/P2Rank and DoGSiteScorer analyses providing independent architecture-level support are presented separately in Fig. 3.

**Figure 3.**
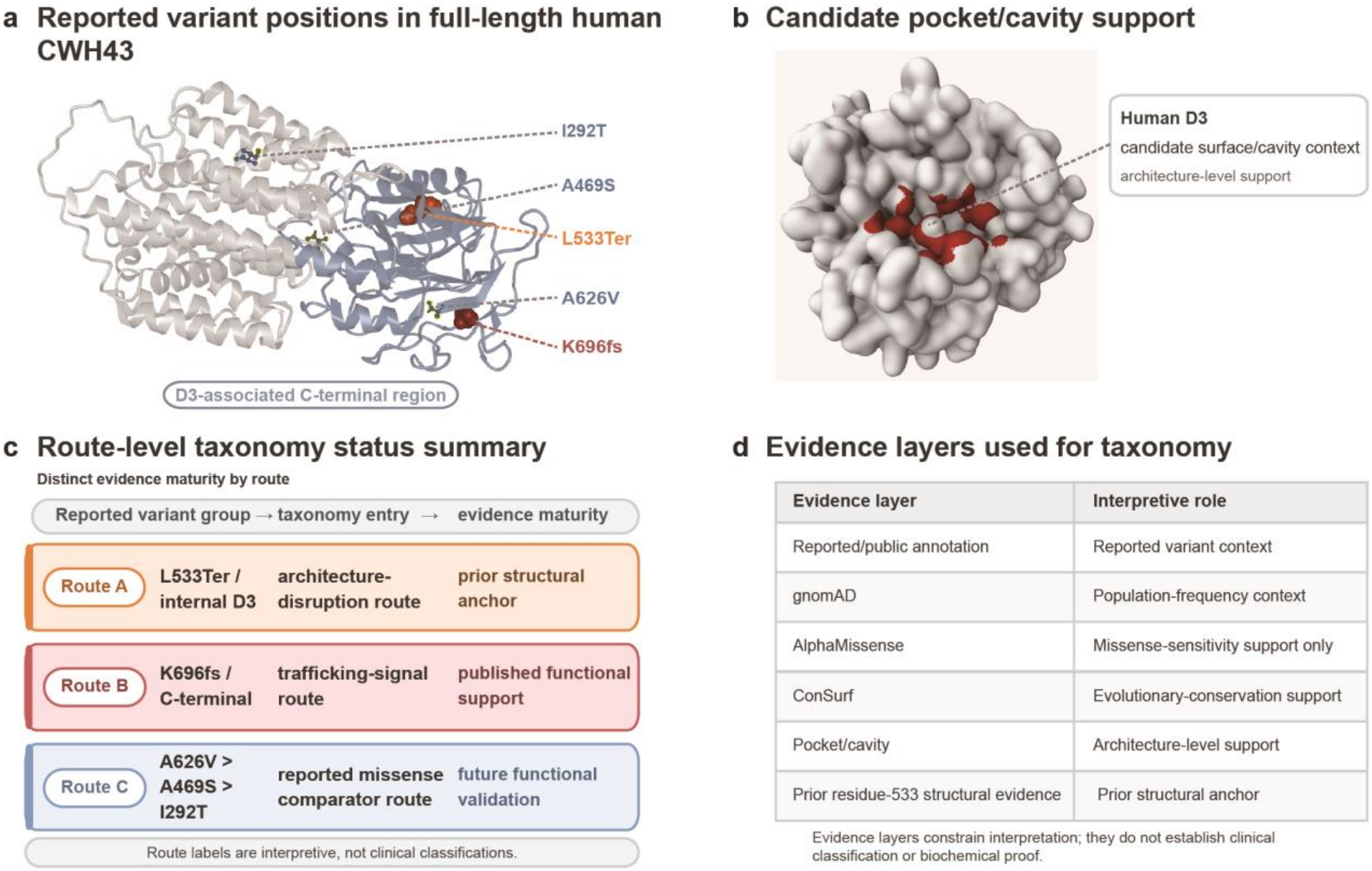
Human structural context supports taxonomy status assignment for reported CWH43 variant groups. a, Full-length human CWH43 structural context showing reported variant positions relative to the D1-D3 architecture. L533Ter/residue-533 truncation, K696fs/Lys696AsnfsTer23, and the reported missense comparators I292T, A469S, and A626V occupy distinct architecture-level contexts, with residue 533 positioned within the D3-associated C-terminal region. b, Candidate pocket/cavity context in human D3. The D3-focused structural view highlights a candidate surface/cavity feature used as architecture-level support. This feature is currently not validated as an active site, binding interface, druggable pocket, or biochemical mechanism. c, Route-level taxonomy status summary for reported variant groups. L533Ter/residue-533 truncation is assigned to an internal D3 architecture-disruption route with prior structural anchor support; K696fs/Lys696AsnfsTer23 is assigned to a C-terminal trafficking-perturbation route with published functional support; and A626V, A469S, and I292T are retained as reported missense comparators prioritized for future testing. Route labels support interpretive grouping and are not clinical classifications. d, Evidence layers used for taxonomy interpretation, including reported/public annotation, gnomAD population-frequency context, AlphaMissense missense-sensitivity support, ConSurf evolutionary-conservation support, candidate pocket/cavity support, and prior residue-533 structural evidence used as a prior structural anchor. These layers constrain interpretation but do not establish clinical classification or biochemical proof.

Integrating domain context, relative AlphaMissense substitution scores, and full-length ConSurf support prioritized A626V as the top reported D3 missense comparator for future testing (Fig. 2d). A626V had an AlphaMissense score of 0.3588 (ambiguous) and full-length ConSurf grade 9, showing the strongest alignment with D3-associated support. A469S had an AlphaMissense score of 0.1306 (likely benign) and full-length ConSurf grade 8 and was retained as a lower-support D3 comparator. I292T had an AlphaMissense score of 0.1402 (likely benign) and full-length ConSurf grade 3, lies outside the D3-centered framework, and is best interpreted as an upstream reported comparator rather than a D3-linked mechanistic candidate. This integrated prioritization reflects regional context and conservation-supported experimental interest rather than an AlphaMissense-only ranking or a clinical pathogenicity classification.

### Human architecture-level support layers inform taxonomy status assignment

Because human variant-context support layers prioritized D3, we next asked whether human structural analyses provide architecture-level support for a D3-associated surface/cavity context intersected by residue 533. In the full-length human CWH43 structural view, L533Ter/residue-533 truncation and K696fs/Lys696AsnfsTer23 were positioned as the two truncating or frameshift anchors, whereas I292T, A469S, and A626V were retained as reported missense comparators. This full-length variant-position map, based on AlphaFold human structural modeling resources, placed residue 533 within the D3-associated C-terminal region rather than a distal unstructured tail (Fig. 3a; Supplementary Fig. S3)^27,28^.

Human PrankWeb/P2Rank analyses provided candidate surface/cavity support for taxonomy assignment^29,30^. In the full-length model, the leading candidate surface feature had a score of 38.01 and probability of 0.941, included 35 residues in total, and contained an 18-residue D3-associated component, of which 13 residues were C-terminal to residue 533. D3-focused PrankWeb/P2Rank identified a leading candidate feature with a score of 6.09 and probability of 0.250, including 16 residues, 12 of which were C-terminal to residue 533 (Fig. 3b; Supplementary Fig. S4; Supplementary Table S3). DoGSiteScorer further identified a C-terminal component with 15/15 residues C-terminal to residue 533 and a boundary-associated component containing residues 532-534 (Supplementary Table S3; Supplementary Fig. S5)^31^. Together, these human architecture-level outputs were used as support layers for assigning L533Ter/residue-533 truncation to the internal D3 architecture-disruption route. They were not used as an independent re-dissection of the residue-533 structural mechanism, and the candidate features are currently not validated as active sites, binding interfaces, druggable pockets, or biochemical mechanisms. Their accessibility and functional relevance in the native membrane-associated state remain to be established.

We then summarized how these architecture-level support layers contribute to the broader variant-effect taxonomy. L533Ter/residue-533 truncation was assigned to an internal D3 architecture-disruption route with prior structural anchor support, K696fs/Lys696AsnfsTer23 was assigned to a distinct C-terminal trafficking-perturbation route with published functional support, and A626V, A469S, and I292T were retained as reported missense comparators prioritized for future testing (Fig. 3c). The evidence layers supporting this taxonomy include reported/public annotation, gnomAD population-frequency context, AlphaMissense missense-sensitivity support, ConSurf evolutionary-conservation support, candidate pocket/cavity support, and prior residue-533 structural evidence used as a prior structural anchor (Fig. 3d). These route labels are intended to organize evidence maturity and testing priorities rather than to define clinical classifications or validated biochemical mechanisms.

### Integrated taxonomy separates internal D3 disruption, C-terminal trafficking perturbation, and missense comparator categories

We therefore integrated reported variant context, public annotation, human variant-context prioritization, human architecture-level support, published K696fs functional evidence, established ER retrieval-signal biology as mechanistic context, and prior residue-533 structural evidence into a CWH43 variant-effect taxonomy (Fig. 4a-d).

**Figure 4.**
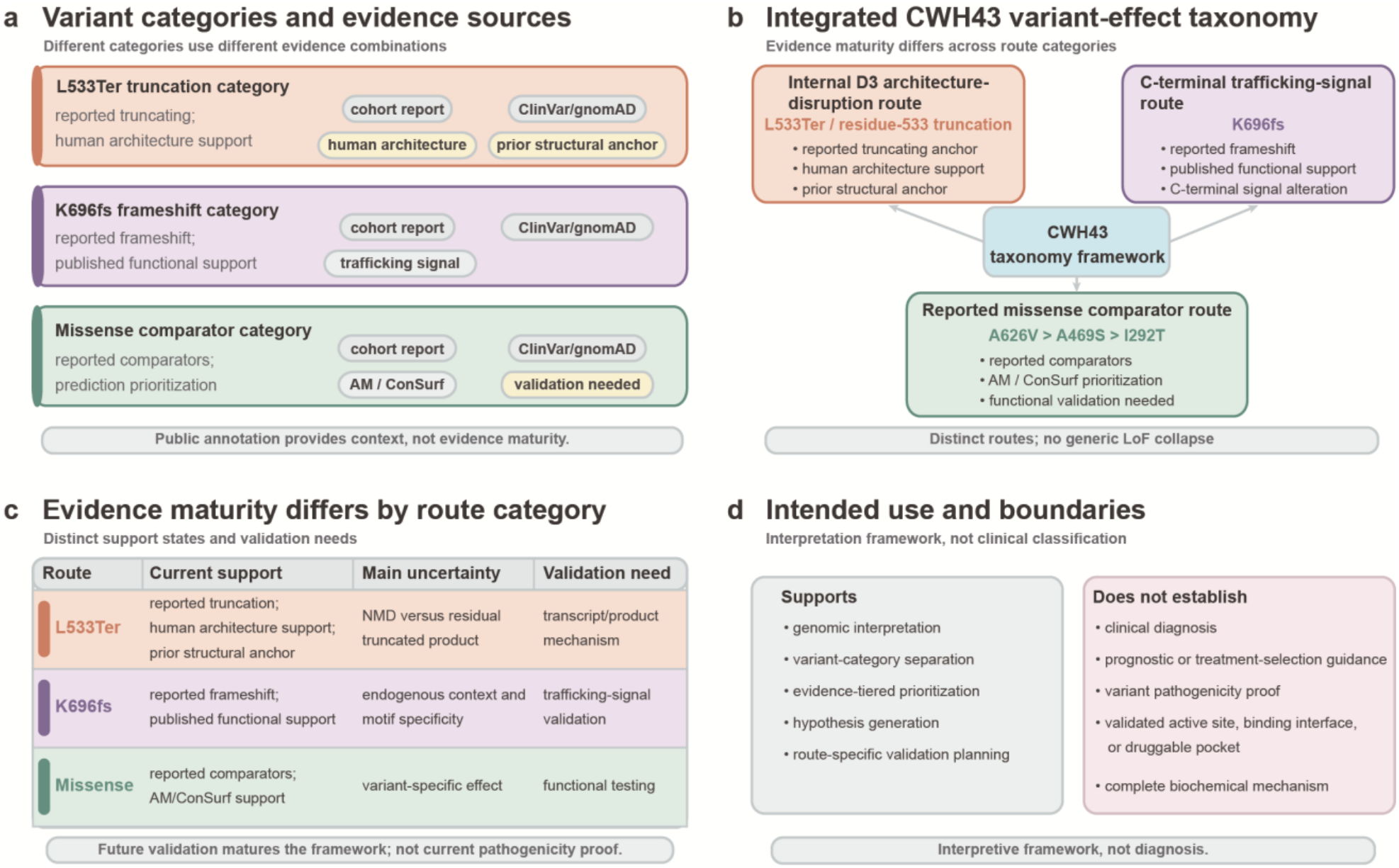
Variant-effect taxonomy framework separates reported CWH43 variant categories by evidence maturity. a, Evidence-source map showing that reported CWH43 variant categories draw on different evidence combinations, including cohort reporting, ClinVar/gnomAD public-annotation context, human variant-context prioritization, human architecture-level support, published functional evidence, and prior structural evidence. These evidence sources are integrated but not treated as interchangeable; public annotation and population context do not imply equal evidence maturity. b, Integrated CWH43 variant-effect taxonomy. L533Ter/residue-533 truncation is assigned to an internal D3 architecture-disruption route supported by reported truncating status, human architecture-level evidence, and prior structural anchor evidence. K696fs/Lys696AsnfsTer23 is assigned to a C-terminal trafficking-perturbation category supported by reported frameshift status, published functional evidence, and C-terminal sequence alteration. A626V, A469S, and I292T are retained as a missense comparator category prioritized by AlphaMissense/ConSurf support and requiring functional validation. These categories are interpretive taxonomy branches and should not collapse into a generic loss-of-function model. c, Evidence maturity matrix showing that each category has a distinct current support state, main uncertainty, and validation need. The L533Ter category requires transcript/product analyses and evaluation of protein biogenesis and stability; the K696fs category requires topology-aware trafficking and motif-specific validation; and the missense comparator category requires variant-specific expression and functional testing. Future experiments can mature the framework but do not define current pathogenicity. d, Intended use and interpretive boundaries. The taxonomy supports genomic interpretation, variant-category separation, evidence-tiered prioritization, hypothesis generation, and category-specific validation planning. It does not establish clinical diagnosis, a prognostic or treatment-selection system, variant-level pathogenicity proof, a validated active site, binding interface, druggable pocket, or complete biochemical mechanism.

The taxonomy organizes the reported variant groups into three interpretive categories. First, L533Ter/residue-533 truncation is assigned to an internal D3 architecture-disruption route supported by its truncating consequence, human architecture-level analyses, and prior residue-533 structural evidence. Second, K696fs/Lys696AsnfsTer23 is assigned to a C-terminal trafficking-perturbation route supported by its altered C-terminal sequence and published functional observations, with dilysine-motif biology providing a candidate mechanistic explanation^20–22^. Third, A626V, A469S, and I292T are retained as missense comparators prioritized by human variant-context support layers (Fig. 4b; Supplementary Fig. S6; Supplementary Table S5). These categories distinguish proximal variant-effect hypotheses rather than collapsing heterogeneous variants into a generic loss-of-function model.

These categories differ in evidence maturity and route-specific validation needs. The L533Ter category requires transcript and protein-product analyses to distinguish nonsense-mediated decay^32^, residual protein production, protein maturation, stability, and functional consequences. The K696fs category requires topology-aware evaluation of C-terminal motif accessibility and ER–Golgi trafficking. The missense comparator category requires variant-specific testing of protein expression, localization, and function within the membrane-associated structural context (Fig. 4c).

The taxonomy separates variant categories by proximal effect hypothesis and evidence maturity, not by clinical pathogenicity. It is intended for genomic interpretation, hypothesis generation, and category-specific validation planning. It does not establish clinical diagnosis, a prognostic or treatment-selection system, variant-level pathogenicity proof, a validated active site, binding interface, druggable pocket, or complete biochemical mechanism (Fig. 4d).

### Evidence integration defines a future validation roadmap for CWH43 variant-effect routes

Finally, we used the variant-effect taxonomy to define future validation priorities while preserving the distinction between current interpretation and future experimental evidence (Fig. 5a-d). Evidence layers, including reported variant observations, public annotation, population context, human variant-context support, architecture-level support, published functional evidence, and prior residue-533 structural evidence, inform the taxonomy, not diagnosis (Fig. 5a).

**Figure 5.**
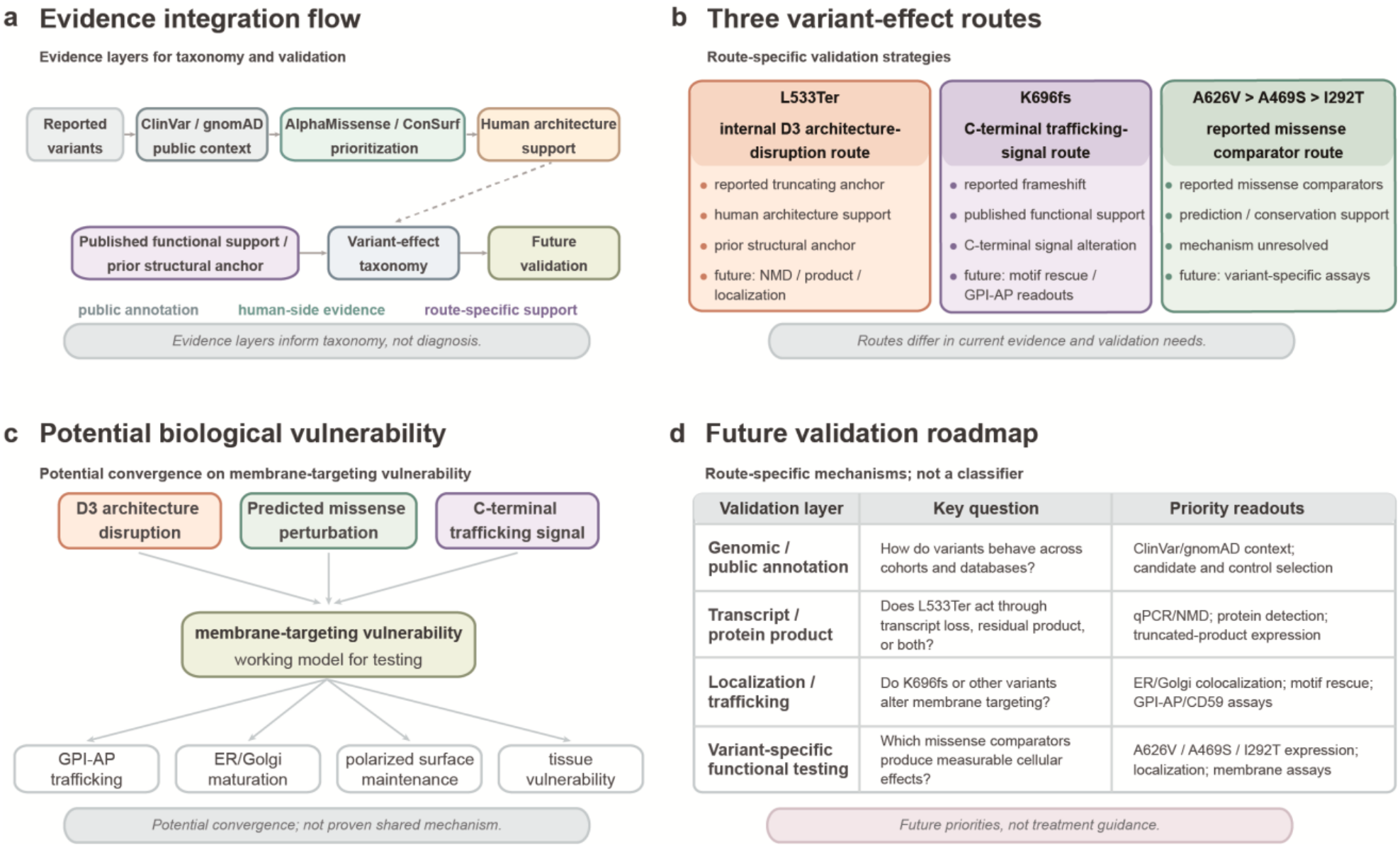
Evidence integration and future validation roadmap for CWH43 variant-effect routes. a, Evidence integration flow showing how reported variant observations, ClinVar/gnomAD public annotation, population context, human variant-context support, human architecture-level evidence, published functional evidence, and prior residue-533 structural evidence feed into variant-effect taxonomy and future validation. Evidence layers inform taxonomy, not diagnosis. b, Three variant-effect routes requiring distinct validation strategies. L533Ter/residue-533 truncation is assigned to an internal D3 architecture-disruption route, K696fs/Lys696AsnfsTer23 to a C-terminal trafficking-perturbation route, and A626V, A469S, and I292T to a missense comparator route prioritized by prediction/conservation support. These routes differ in current evidence and validation needs. Protein biogenesis and stability, C-terminal topology and motif accessibility provide additional considerations for the schematic validation strategies. c, Potential biological convergence in which distinct proximal variant effects may influence CWH43 abundance, maturation, localization, or functional competence and subsequently contribute to overlapping membrane-associated phenotypes. Candidate downstream outcomes include GPI-anchor-related trafficking, ER/Golgi maturation, polarized surface maintenance, and selective tissue vulnerability. The model defines testable relationships rather than an established shared mechanism. d, Future validation roadmap. Genomic/public annotation review, candidate and control selection, transcript/protein-product analysis, localization and trafficking assays, GPI-AP/CD59 readouts, and variant-specific functional testing can be used to test route-specific mechanisms. Additional priorities include protein stability and topology-aware motif accessibility tests. gnomAD-derived unreported variants may support future candidate and control selection but are not NPH-associated anchors in the current taxonomy. The roadmap identifies future priorities, not treatment guidance.

The L533Ter/residue-533 truncation route requires transcript and protein-level testing to distinguish nonsense-mediated decay, residual truncated-product production, protein biogenesis and stability, and functional consequences. The K696fs/Lys696AsnfsTer23 route requires assessment of C-terminal topology, motif accessibility, ER–Golgi trafficking, and GPI-anchor-related membrane readouts. The reported missense comparators require variant-specific expression, localization, membrane association, and functional testing (Fig. 5b,d).

The roadmap proposes CWH43-dependent membrane-targeting vulnerability as a testable convergence model. Distinct proximal variant effects may influence CWH43 abundance, maturation, localization, or functional competence, potentially leading to overlapping membrane-associated phenotypes. Candidate readouts include membrane organization, GPI-anchor-related trafficking, ER/Golgi maturation, and polarized surface maintenance in vulnerable cellular contexts (Fig. 5c).

A framework for selecting population-observed CWH43 candidate and control variants from gnomAD was outlined for future functional testing; no additional unreported variants were assigned as NPH-associated anchors (Fig. 5d; Supplementary Fig. S7; Supplementary Table S7). More systematic population-scale prioritization of unreported CWH43 variants is reserved for a subsequent computational study.

Together, these analyses define an evidence-tiered CWH43 variant-effect taxonomy that separates reported variant context, public annotation, human variant-context prioritization, architecture-level support, published functional evidence, and future validation needs without converting the framework into clinical diagnosis, pathogenicity proof, or treatment guidance.

## Discussion

This study provides an evidence-tiered CWH43 variant-effect taxonomy that complements population-aware genetic interpretation^11^ with route-specific molecular hypotheses and experimental priorities. Rather than treating reported *CWH43* variants as a single generic loss-of-function group, the framework distinguishes internal D3 architecture disruption represented by L533Ter, C-terminal trafficking perturbation represented by K696fs, and missense comparators represented by A626V, A469S, and I292T. These categories integrate reported genetic context, public annotation, human variant-context and structural analyses, and available functional evidence while recognizing differences in evidence maturity. The central contribution is a molecular interpretation framework that can guide variant-specific functional investigation of a multi-pass membrane protein whose endogenous biology remains incompletely defined.

Public annotation and population observation provide essential context for evaluating reported CWH43 variants^16–18^. However, neither population observation nor a computationally prioritized molecular effect is sufficient to establish variant-specific disease causality. Population evidence, structural context, and functional observations therefore contribute complementary information to the present taxonomy.

The K696fs category illustrates why truncating or frameshift-associated variants should not be collapsed into a single generic loss-of-function model. Unlike L533Ter, which interrupts the internal D3 architecture, K696fs modifies the extreme C-terminal sequence. Prior CWH43 work reported loss of the putative YF export signal, gain of a KKXX/KKKS-like sequence, altered ER/Golgi localization, and failure of the mutant protein to rescue CD59 lipid-microdomain association^8^. Established dilysine-motif biology provides a candidate explanation for altered trafficking, although direct recognition by cytosolic coatomer requires appropriate C-terminal orientation and motif accessibility^20–22^. Altered protein maturation or reduced ER export competence could also contribute to the observed localization phenotype. Distinguishing these possibilities will require topology-aware functional analysis and motif-specific validation. We therefore interpret K696fs as a C-terminal trafficking-perturbation route while retaining altered trafficking-signal function as a testable proximal mechanism.

The internal D3 architecture-disruption route raises a different set of mechanistic questions. The residue-533 truncation may reduce transcript availability through nonsense-mediated decay^32^, whereas any residual translated product is predicted to lack an intact C-terminal architecture^23^. In a multi-pass membrane protein, such disruption may affect not only the structural and functional properties of the residual product but also its biogenesis, assembly, maturation, and stability. Distinguishing transcript loss, defective protein maturation, and impaired residual protein function will therefore be important for understanding the molecular consequences of L533Ter. This provides a complementary rationale for separating the residue-533 truncation from the C-terminal trafficking perturbation associated with K696fs.

Human variant-context AlphaMissense and ConSurf analyses provide orthogonal support layers for interpreting reported missense comparators and CWH43 protein regions^24–26^. The enrichment of AlphaMissense-sensitive residues and ConSurf-high residues in D3 supports this C-terminal module as a prioritized region for variant-effect interpretation. However, these metrics should not be read as mechanistic or pathogenicity classifiers. AlphaMissense estimates predicted missense sensitivity, and ConSurf captures evolutionary conservation; neither establishes disease causality or functional mechanism on its own. In this framework, these tools prioritize A626V, A469S, and I292T for future functional testing rather than defining variant-specific pathogenic mechanisms. A626V emerges as the prioritized D3 missense comparator because it combines D3 context, a relatively higher AlphaMissense substitution score, and high full-length ConSurf conservation. A469S provides an additional D3 comparator, whereas I292T represents an upstream comparator outside the D3-centered framework. These variants are informative for comparing distinct structural contexts rather than simply establishing a single ranking of predicted severity. Beyond conservation and predicted missense sensitivity, membrane-associated structural context provides an additional consideration for variant-specific functional testing. Retaining I292T is useful for investigating potential effects outside the D3 module without assuming that all missense variants perturb the same molecular process.

Human AlphaMissense, ConSurf, PrankWeb/P2Rank, and DoGSiteScorer analyses are best interpreted as support layers for regional prioritization and taxonomy assignment^24–31^. The human structural outputs support a D3-associated architecture-level context intersected by residue 533, but they do not establish variant pathogenicity, and the candidate features are currently not validated as active sites, binding interfaces, druggable pockets, or biochemical mechanisms. Their main value in the present framework is to provide human variant-context and architecture-level support that complements, but does not replace, prior residue-533 structural evidence and future functional validation. The membrane-associated organization of full-length CWH43 may further constrain the accessibility and functional relevance of these structural features.

gnomAD-derived unreported CWH43 coding variants were not treated as NPH-associated anchors in the current taxonomy. Instead, we outline criteria for their future selection as candidates or controls; individual unreported variants have not been prioritized here. This distinction is important because population-observed variants can be informative for selecting tolerated controls or computationally prioritized candidates, but they do not establish disease association without cohort, segregation, or functional support^17,18^. A systematic population-scale prioritization of unreported CWH43 variants, integrating gnomAD frequency, ClinVar annotation, AlphaMissense, ConSurf, and structural context, is reserved for a subsequent computational study.

Population-level interpretation remains important for understanding the biological significance of CWH43 variants. Our recent population-aware reassessment of L533Ter and K696fs documented homozygous and biallelic carriage, weak heterozygous loss-of-function constraint, and heterogeneous case-control estimates across cohorts^11^. These observations constrain uniformly high-penetrance interpretations, particularly a highly penetrant recessive model, while leaving open a context-dependent susceptibility contribution. Population observation and molecular perturbation address different biological questions: a variant may alter protein architecture, maturation, localization, or function without producing a uniform clinical outcome across carriers. Age, genetic background, cellular context, and tissue-specific vulnerability may modulate the relationship between proximal molecular effects and disease manifestation. The present taxonomy complements population-aware genetic interpretation by organizing molecular hypotheses and experimental priorities rather than deriving penetrance or disease risk from structural predictions.

The variant-effect taxonomy provides a framework for investigating biological convergence across distinct proximal molecular routes. Internal D3 disruption, C-terminal trafficking perturbation, and missense-associated changes may influence different aspects of CWH43 abundance, maturation, localization, or functional competence. The membrane-associated organization of CWH43 provides a relevant context for examining these effects and their dependence on cellular environment. Despite distinct proximal mechanisms, different variants may produce partially overlapping downstream phenotypes involving GPI-anchor-related trafficking, membrane organization, ER/Golgi maturation, or polarized surface maintenance. This proposed convergence on CWH43-dependent membrane-targeting vulnerability can be evaluated by combining protein-level analyses with membrane-associated functional readouts. Conversely, distinct downstream responses would support route-specific rather than shared functional consequences. The convergence model provides a testable framework for relating variant-specific molecular effects to selective cellular and tissue vulnerability.

Several limitations should be considered. First, the taxonomy is based primarily on canonical protein-level interpretation and does not systematically address tissue-specific transcript usage, alternative isoforms, or isoform-dependent variant consequences. Second, public annotation, population observation, and computational analyses provide complementary interpretive context but do not independently establish molecular function or clinical pathogenicity. Candidate surface/cavity features are not validated active sites, binding interfaces, or druggable pockets. Third, the native membrane topology, protein maturation pathways, and functional accessibility of CWH43 structural features remain incompletely resolved. In particular, the proximal mechanism underlying the published K696fs trafficking phenotype requires topology-aware and motif-specific validation. Finally, reported missense comparators and candidate-control variants require direct functional testing. These limitations define the experimental questions that follow from the present evidence-tiered framework.

Future work should test route-specific mechanisms through targeted experimental validation. For L533Ter/residue-533 truncation, priorities include transcript abundance, nonsense-mediated decay sensitivity^32^, residual protein-product detection, protein biogenesis and stability, localization, and functional rescue. For K696fs/Lys696AsnfsTer23, C-terminal topology, motif accessibility, motif-specific rescue, and ER–Golgi trafficking should be evaluated together with GPI-anchor-related membrane readouts^8,20–22^. For reported missense comparators, variant-specific expression, maturation, localization, membrane association, and functional assays are needed to determine whether computational prioritization corresponds to measurable molecular effects. Comparisons across relevant cellular contexts may further clarify whether distinct variant effects converge on shared membrane-associated phenotypes or remain mechanistically separate. Updated cohort analyses and public database reannotation should refine population context and future candidate selection.

Although developed for *CWH43*-associated NPH, this framework addresses a broader challenge in genomic medicine: organizing heterogeneous genetic and molecular evidence when variant discovery advances faster than functional validation. For incompletely characterized membrane proteins, structural context, membrane organization, protein maturation, and signal accessibility may provide important considerations for distinguishing variant-effect routes and designing informative functional assays. Integrating these considerations with population evidence and available functional observations can help prioritize experiments without prematurely converting molecular hypotheses into clinical classifications.

CWH43 therefore provides a tractable example of how population-aware genetic interpretation and route-specific molecular investigation can complement each other. The present taxonomy establishes a structured basis for testing distinct variant effects, their potential membrane-associated convergence, and the cellular contexts in which these effects become biologically relevant.

## Materials and methods

### Analytical framework and variant-effect taxonomy construction

Reported CWH43 coding variants were organized into an evidence-tiered framework centered on five reported variants or variant groups: L533Ter/residue-533 truncation, K696fs/Lys696AsnfsTer23, A626V, A469S, and I292T. L533Ter/residue-533 truncation was treated as an internal D3 truncating anchor. K696fs/Lys696AsnfsTer23 was treated as a C-terminal frameshift/trafficking-perturbation comparator with published functional support for altered trafficking. A626V, A469S, and I292T were treated as reported missense comparators rather than established pathogenic variants. Variant mapping was performed using the MANE/canonical full-length CWH43 protein framework. The operational CWH43 domain framework used in this study divided human CWH43 into D1 (1-190), D2 (191-406), and D3 (407-699); systematic transcript- or isoform-specific analyses were not performed. This operational partition was used consistently for the regional structural and variant-context analyses reported here and does not imply experimentally established membrane-topology boundaries.

Variant labels were harmonized across literature reports, public databases, and computational analyses. Public annotation and population frequency were treated as contextual evidence layers, and route labels were used for molecular interpretation and experimental prioritization rather than ACMG-like clinical classifications^19^. Membrane topology, protein maturation, and trafficking-signal accessibility were considered in interpreting route-specific mechanisms and designing future validation strategies, rather than used as additional computational classification criteria.

### Public annotation and population-context analysis

ClinVar and gnomAD were queried to obtain public annotation and population-context information for the five reported variants or variant groups^16–18^. For ClinVar, we recorded the matched variant entry, clinical significance, review status, Variation ID when available, associated condition field, and access date. For gnomAD, we recorded allele count, allele number, overall allele frequency, population-specific maximum allele frequency, homozygote count, transcript consequence where available, and access date. ClinVar and gnomAD records were accessed on May 5, 2026. Specific variant identifiers, public annotation fields, population-frequency information, and access dates are provided in Supplementary Table S1. The archived summary does not specify the gnomAD dataset release; the recorded values are retained as a dated snapshot.

ClinVar and gnomAD data were interpreted as public annotation and population-observation context. They were not used as standalone evidence to assign pathogenicity or benignity in the setting of normal pressure hydrocephalus. Population-observed variants not reported in NPH cohorts were considered as a potential source of future candidates and controls, without assigning individual unreported variants as NPH-associated anchors in the current taxonomy. The population-level findings reported in our population-aware genetic reassessment^11^ provide additional interpretive context. Both studies address the same reported variants and draw on overlapping public population resources; the present study focuses on molecular route assignment and functional prioritization rather than repeating population-level inheritance and penetrance analyses.

### AlphaMissense-based missense-sensitivity analysis

AlphaMissense was used as a predicted missense-sensitivity support layer^24^. Human CWH43 residue-level or substitution-level AlphaMissense scores were mapped to the operational D1-D3 framework. For regional enrichment analyses, residues carrying the archived binary AM_sensitive_flag (Supplementary Table S4) were counted within D3 and compared with the upstream D1/D2 background. For reported missense comparator prioritization, exact substitution scores were extracted for A626V, A469S, and I292T.

The AlphaMissense scores used for reported missense comparators were 0.3588 for A626V, 0.1306 for A469S, and 0.1402 for I292T. AlphaMissense was used for missense prioritization only and was not treated as a clinical pathogenicity or mechanistic classifier. Truncating and frameshift variants were displayed as variant-context references but were not interpreted using AlphaMissense.

### ConSurf-based evolutionary conservation analysis

ConSurf was used as an evolutionary-conservation support layer^25,26^. Human full-length CWH43 ConSurf output was used to extract conservation grades for reported missense comparators across the full protein. D3-focused ConSurf output was used to support D3-centered analyses where applicable. Regional enrichment used the archived combined human/rat conservation flag (ConSurf_high_human_rat; Supplementary Table S4), distinct from the human full-length grades used for individual missense comparators.

For reported missense comparators, full-length ConSurf grades were extracted to allow consistent comparison across D3 and non-D3 variants. The full-length ConSurf grades used for reported missense comparators were grade 9 for A626, grade 8 for A469, and grade 3 for I292. ConSurf was interpreted as evolutionary-conservation support and was not used as direct evidence of disease causality or functional mechanism.

### Enrichment and correction analyses

Enrichment analyses were performed using two-by-two contingency tables comparing the number of residues meeting the relevant support criterion in the test region or residue set versus the background region. For binary flags, two-sided Fisher’s exact tests were used to calculate odds ratios and nominal P values. Multiple-testing correction was performed using Benjamini-Hochberg false discovery rate and Bonferroni correction across the predefined set of 63 tests (seven comparison groups, nine tests per group).

The primary regional comparison tested D3 against D1/D2 for AlphaMissense-sensitive and ConSurf-high residues. Supportive analyses tested the 18-residue prior structural-anchor/Pocket 1-linked D3 surface-associated set against a D3 non-pocket background. These focused residue-set analyses were interpreted as supportive convergence evidence for prioritization, not as active-site, binding-interface, or druggable-pocket validation. Selected test results, denominators, odds ratios, nominal P values, and the 63-test correction summary are provided in Supplementary Table S4. The binary flag construction rules, exact mapping of the prior-anchor residue set, and test used for the supplementary continuous-score contrast are not specified in the archived summary; these analyses therefore cannot be fully reconstructed from the summary alone.

### Human PrankWeb/P2Rank candidate surface-feature analysis

Human CWH43 candidate surface features were analyzed using PrankWeb/P2Rank on both the full-length human CWH43 structure and an extracted human D3 region^29,30^. For the full-length analysis, the leading candidate surface feature was recorded with rank, score, probability, total residue count, number of D3-associated residues, and number of D3-associated residues C-terminal to residue 533. For the D3-focused analysis, the corresponding rank, score, probability, residue count, and residue-position relationship to residue 533 were recorded.

The full-length leading feature had a score of 38.01, probability of 0.941, and included 35 residues in total, including an 18-residue D3-associated component with 13 residues C-terminal to residue 533. The D3-extracted leading feature had a score of 6.09, probability of 0.250, and included 16 residues, of which 12 were C-terminal to residue 533. These analyses were used as human architecture-level support for a candidate surface/cavity context and were not interpreted as evidence for a validated active site, binding interface, or druggable pocket.

### Human D3 DoGSiteScorer cavity-component analysis

DoGSiteScorer was used to identify candidate cavity components in the human D3 structural model^31^. Component labels, residue lists, volumes where applicable, and relationship to residue 533 were recorded. Main-text interpretation focused on architecture-level support rather than biochemical-site assignment.

In the D3 DoGSiteScorer output, one C-terminal component contained 15/15 residues C-terminal to residue 533, and one boundary-associated component contained residues 532-534. These components were used to support the presence of human D3 candidate cavity features near the residue-533 boundary. DoGSiteScorer outputs were not interpreted as experimentally validated active sites, binding interfaces, druggable pockets, or biochemical mechanisms.

### Use of prior structural evidence

Prior residue-533 structural evidence^23^ was used as a prior structural anchor for the L533Ter internal D3 architecture-disruption route. In the current manuscript, this prior evidence was summarized at the category and route-entry level and was not re-displayed as detailed rat structural mechanism. Specifically, rat scaffold views, retained/deleted D3 contact maps, residue-pair exemplars, boundary-distance metrics, and rat-specific enrichment statistics were not used as current main-figure results. This separation was maintained to distinguish the present human variant-context taxonomy from prior residue-533 structural analysis.

### K696fs C-terminal sequence and trafficking interpretation

K696fs/Lys696AsnfsTer23 was assigned to a C-terminal trafficking-perturbation category based on published CWH43 functional evidence, including altered ER/Golgi localization and impaired rescue of CD59 lipid-microdomain association^8^. The altered C-terminal sequence was interpreted with reference to established ER export and dilysine-type retrieval-signal biology^20–22^. Motif-dependent trafficking was considered a candidate proximal mechanism whose interpretation requires appropriate membrane orientation and motif accessibility. Route assignment was therefore based on the reported sequence and functional context rather than on an experimentally established mechanism of direct coatomer recognition.

### Figure assembly and visualization

Figures were assembled as editable SVG schematics using a standardized layout for visual consistency across figures. Figure panels were designed to separate reported variant context, public annotation, computational prioritization, human architecture-level support, taxonomy status, evidence-maturity framework, and future validation roadmap. Final artwork was exported as SVG and PNG for visual quality control. Structural panels were generated from human CWH43 structural views, PrankWeb/P2Rank outputs, and DoGSiteScorer outputs and were incorporated into publication-style schematics.

No image-generation or style-transfer tools were used to generate scientific figure content. Computational and database outputs were used as source data, and figures were assembled through vector-based editing and scripted layout operations.

### Ethics statement

This study used publicly available databases and computational analyses and did not involve recruitment of human participants, collection of human biospecimens, animal experiments, or access to identifiable private human data. Ethical approval and consent to participate were not required for this study. Previously published human and animal studies discussed for background or interpretation were conducted under the approvals reported in the original publications.

### Use of artificial intelligence-assisted tools

During manuscript preparation, the authors used large language model-based tools, including ChatGPT and Claude, for guidance on publicly available structural and sequence-analysis tools, language editing, figure-legend harmonization, and consistency checks. These tools were not used to generate primary scientific data or make unsupervised scientific conclusions. All scientific content, analyses, and interpretations were reviewed and verified by the authors, who take full responsibility for the final manuscript.

### Reproducibility

All analyses described in this study rely on publicly available databases, public or user-generated structural outputs, and predefined computational tools. Source AlphaFold structures^27,28^, AlphaMissense substitution scores^24^, ConSurf outputs^25,26^, PrankWeb/P2Rank outputs^29,30^, DoGSiteScorer outputs^31^, and ClinVar/gnomAD records^16–18^ used for public annotation context are summarized in the supplementary files with corresponding accession information or access dates where applicable.

### Interpretive boundaries

All computational and public-database analyses were interpreted within predefined boundaries. ClinVar and gnomAD were treated as public annotation and population-context resources. AlphaMissense and ConSurf were treated as support layers for missense prioritization and evolutionary-conservation context, not as standalone pathogenicity or mechanistic classifiers. PrankWeb/P2Rank and DoGSiteScorer were treated as candidate surface/cavity and architecture-level support tools. Variant mapping was performed within the MANE/canonical full-length protein framework, and systematic transcript- or isoform-specific analyses were not performed. The taxonomy was used to support genomic interpretation, hypothesis generation, evidence-tiered prioritization, and route-specific experimental planning. It was not used as clinical diagnosis, a prognostic model, treatment-selection guidance, an ACMG-like classification framework, or definitive pathogenicity classification^19^. Membrane-associated structural and functional considerations informed mechanistic interpretation and future validation but did not constitute an independent variant-classification score.

## Data availability

Summary data supporting the main findings of this study are included in the article and its supplementary information files. Source data were obtained from publicly available resources, including the AlphaFold Protein Structure Database, AlphaMissense, ConSurf, PrankWeb/P2Rank, DoGSiteScorer, ClinVar, and gnomAD. Available accession information, access dates, and analysis-derived summaries are provided in the supplementary files. Additional analysis-derived intermediate files and figure source materials are available from the corresponding author upon reasonable request.

## Code availability

No new custom software was developed for this study. Analysis and figure-assembly scripts used to organize data, perform enrichment summaries, and generate manuscript figures are not publicly available but may be made available to qualified researchers upon reasonable request from the corresponding author.

## Acknowledgements

We thank the members of our research group for helpful discussions and technical or organizational support during this study.

## Author contributions

Z.Y., Y.L., J.W., H.C., A.L., and D.Y. conceived and designed the study. Z.Y., Y.L., and J.W. performed computational analyses, data integration, figure organization, and manuscript revision. Z.W. and Y.C. contributed to data collection, analysis support, and manuscript discussion. H.C., A.L., and D.Y. supervised the work. H.C. and D.Y. acquired funding. Z.Y., Y.L., J.W., H.C., A.L., and D.Y. wrote and revised the manuscript. All authors reviewed, edited, and approved the final manuscript.

## Supplementary information

**Supplementary Tables S1-S7 and Supplementary Figures S1-S8** provide supporting materials for variant annotation, residue mapping, structural-output review, evidence separation, and candidate and control prioritization for the CWH43 variant-effect taxonomy. Supplementary Table S1 summarizes reported CWH43 variants, ClinVar/gnomAD public annotation, population context, and taxonomy assignment. Supplementary Table S2 provides human-centric variant-position mapping, module assignment, taxonomy-route support, validation needs, and module-level cross-species transferability notes. Supplementary Table S3 summarizes human PrankWeb/P2Rank and DoGSiteScorer source data for D3 architecture-level support. Supplementary Table S4 reports AlphaMissense-sensitive and ConSurf-high enrichment analyses with multiple-testing correction. Supplementary Table S5 summarizes how prior residue-533 structural evidence is used as a prior structural anchor for the residue-533 truncation without redisplaying detailed rat structural mechanism. Supplementary Table S6 summarizes K696fs published functional evidence and candidate ER retrieval-motif interpretation. Supplementary Table S7 outlines a framework for selecting gnomAD-derived candidates and controls for future candidate and control selection, functional testing, and population-scale prioritization.

**Supplementary Figures S1-S8** provide supporting visualizations for reported variants and module-level architectural correspondence, enrichment correction, human structural-model confidence, PrankWeb/P2Rank outputs, representative DoGSite cavity outputs, prior structural anchor context, a framework for future gnomAD-derived candidate-control selection, and K696fs C-terminal sequence and trafficking interpretation.

## Supplementary figure legends

**Supplementary Figure S1. Rat scaffold, human architecture support, and module-level transferability.** This figure summarizes the rat reference scaffold, human AlphaFold architecture support, residue-533 truncation framing, and cross-species module-level transferability used to contextualize the CWH43 variant-effect taxonomy. Prior residue-533 structural evidence is used as a prior structural anchor for the L533Ter/residue-533 truncation route, whereas human architecture panels provide module-level support without implying complete residue-wise equivalence. Panel S1b provides schematic architecture-level support for the human D3-associated C-terminal region. This figure should be interpreted together with Supplementary Table S2, which provides human CWH43 variant-position mapping, module assignment, taxonomy-route support, validation needs, and module-level cross-species transferability notes rather than a complete human-rat-mouse residue conversion table.

**Supplementary Figure S2. Correction and robustness support for AlphaMissense-sensitive and ConSurf-high enrichment analyses.** Supplementary enrichment and correction analyses are shown for AlphaMissense-sensitive and ConSurf-high residue distributions across the operational CWH43 domain framework. These analyses support D3-centered prioritization and reported missense-comparator prioritization for future testing, but they are not used as standalone pathogenicity or mechanistic classifiers. The figure supports Fig. 2 by distinguishing corrected D3-level enrichment, Pocket 1 versus D3 non-pocket support, supplementary deleted-side Pocket 1 subset support, cross-boundary support layers, and cautionary controls. Deleted-side Pocket 1 subset odds ratios are retained as supplementary support only and are not displayed in Fig. 2c. Variant-position and taxonomy-route support are summarized separately in Supplementary Table S2.

**Supplementary Figure S3. Human CWH43 AlphaFold confidence support.** Human CWH43 AlphaFold confidence views are provided to support architecture-level interpretation of the full-length model and the D3-associated C-terminal region. These confidence summaries are used to evaluate suitability for structural-context interpretation rather than to establish a biochemical mechanism, pocket/contact analysis, or residue-level cross-species equivalence. Panel S3b provides the detailed human pLDDT profile, distinct from the schematic architecture-level summary in Supplementary Fig. S1b.

**Supplementary Figure S4. Human PrankWeb/P2Rank candidate surface/cavity support.** Human PrankWeb/P2Rank outputs are shown for full-length CWH43 and the D3-extracted model to support candidate surface/cavity interpretation near the residue-533-associated C-terminal region. These outputs provide architecture-level support for Fig. 3 candidate surface/cavity framing and do not establish a validated active site, binding interface, druggable pocket, or biochemical mechanism.

**Supplementary Figure S5. Representative human D3 DoGSiteScorer cavity outputs.** Representative DoGSiteScorer cavity outputs from the human D3-extracted model are shown for P0, P2, and P3. These outputs support the presence of candidate cavity-associated structural features within the human D3 region and are used as architecture-level support only. The panels do not identify a validated active site, binding interface, druggable pocket, or disease mechanism.

**Supplementary Figure S6. Prior structural evidence as route-level anchor for the L533Ter internal D3 architecture-disruption route.** Prior residue-533 structural evidence is summarized as route-level support for interpreting L533Ter/residue-533 truncation within an internal D3 architecture-disruption route. In the current variant-effect taxonomy manuscript, this prior work is retained as a prior structural anchor and boundary-aware context rather than re-displayed as new residue-level rat structural evidence. The figure clarifies that module/category-level transferability is used for interpretation and validation planning, without claiming complete residue-level revalidation in the current manuscript. This framing is aligned with Supplementary Table S5, which defines how prior residue-533 structural evidence is used as a prior structural anchor.

**Supplementary Figure S7. Framework for selecting gnomAD-derived CWH43 candidates and controls.** Population-observed CWH43 coding variants provide a potential source of candidates and controls for downstream computational prioritization and future functional testing. No individual unreported variants are prioritized here; the framework does not establish NPH-associated anchors, pathogenicity rankings, clinical diagnostic classifiers, or treatment-selection guidance. When future prioritization permits separation, variants may be selected as candidate variants or control variants according to computational, population, and functional-testing context. Reserve status supports candidate and control selection only. This framing is aligned with Supplementary Table S7, which outlines future candidate-control selection rather than a finalized variant list.

**Supplementary Figure S8. C-terminal sequence alteration and trafficking-perturbation support for K696fs.** Published CWH43 evidence is summarized to distinguish the altered C-terminal sequence, ER/Golgi localization phenotype, and CD59 lipid-microdomain rescue outcome. Established dilysine-motif biology provides a candidate trafficking mechanism whose functional interpretation depends on C-terminal membrane orientation and accessibility. The figure defines a rationale for topology-aware and motif-specific functional validation of K696fs.

